# Single-cell meta-analysis reveals cell-type-specific transcriptional responses to cardiac injury in zebrafish

**DOI:** 10.64898/2026.12.16.774702

**Authors:** Sayed Mashequl Bari, Fouzia Mostafa, Zabid Rahman, Muhaiminur Hossain, Md. Arifur Rahman, Mahmuda Begum, Md. Mostafa Uddin Helal

## Abstract

Zebrafish (*Danio rerio*) regenerate cardiac tissue after injury, yet single-cell findings remain fragmented across independent studies, injury models, and time points. To identify cell-type-resolved injury-response programs that are consistent across studies, we integrated three independent zebrafish heart single-cell RNA-sequencing datasets (GSE227190, GSE159032, GSE262689; 22 samples, 77,375 high-quality cells, 0–14 days post-injury) using reciprocal principal-component analysis, and annotated clusters with a combined marker, database, and literature framework. Injury-responsive differential expression was computed per cell-type cluster using pseudobulk aggregation and DESeq2, followed by per-cluster Gene Ontology and KEGG over-representation analysis, and pseudotime trajectories were inferred with Monocle3. Integration resolved 26 transcriptionally distinct clusters, and the injury response was partitioned across cell types rather than being uniform. Three stromal populations (epicardial cells, perivascular cells, and fibroblasts) converged independently on an extracellular-matrix (ECM) organization and remodeling program (epicardial ECM organization, adjusted p = 6.9×10⁻¹⁵), the most reproducible cross-dataset signal. Macrophages up-regulated actin-filament dynamics and neutrophils a glycolytic program, consistent with immune activation. Pseudotime inference further resolved cell-type-specific dynamics: fibroblasts showed progressive transcriptional advancement at 7–14 days post-injury and macrophages a sharp, transient shift at 1-day post-injury, whereas cardiomyocyte and endocardial populations showed no consistent injury-associated trajectory. This integrated atlas provides a cell-resolved transcriptional resource for zebrafish cardiac repair and identifies a shared stromal ECM program as its most reproducible, cross-dataset-consistent feature.

## Introduction

Cardiovascular diseases, particularly myocardial infarction and ischemic heart injury, remain the leading causes of morbidity and mortality globally [1]. Unlike lower vertebrates, the adult mammalian heart exhibits extremely limited regenerative potential following ischemia-reperfusion or myocardial infarction, frequently leading to progressive heart failure [2]. In stark contrast, zebrafish (*Danio rerio*) possess a remarkable capacity to regenerate cardiac tissue after injury through intricate molecular and cellular programs, establishing them as an invaluable model organism for elucidating the mechanisms of heart regeneration [3]. This profound disparity in regenerative capacity between mammals and lower vertebrates represents both a fundamental biological enigma and a significant therapeutic opportunity.

The regenerative process in zebrafish encompasses a series of temporally coordinated events, including modulation of the inflammatory response, cardiomyocyte proliferation, extracellular matrix remodeling, and scar resolution [4, 5]. Notably, Poss and colleagues [6] demonstrated that zebrafish achieve complete heart regeneration within two months following 20% ventricular resection, driven by robust cardiomyocyte proliferation that effectively overcomes scar formation [6]. These events are orchestrated by interconnected molecular networks. The Hippo-Yap/Taz pathway promotes cardiomyocyte proliferation via Yap-mediated activation of proliferative gene programs [7], while multiple developmental signaling cascades, including Wnt/β-catenin, MAPK/ERK, FGF, Notch, and BMP pathways, converge to regulate cardiomyocyte dedifferentiation and metabolic reprogramming [8, 9]. Cardiogenic transcription factors Gata4 [10] and Tbx20 [11] reactivate embryonic developmental programs, driving border zone cardiomyocyte proliferation and extracellular matrix remodeling. These functions are conserved across vertebrates, including mammals [6]. Furthermore, these transcriptional networks are modulated by regulatory microRNAs, such as miR-133 and miR-29, which fine-tune cell cycle re-entry and cardiomyocyte proliferation [8].

Recent advancements in single-cell RNA sequencing (scRNA-seq) have revolutionized the ability to dissect complex cellular heterogeneity and dynamic transcriptomic changes underlying heart regeneration with unprecedented resolution [12]. This technique enables the profiling of individual cell transcriptomes, facilitating the identification of discrete cell populations, their temporal gene expression patterns, and systematic comparison of conserved versus injury-specific signatures across various cardiac injury models [13, 14]. These studies have unveiled several key principles governing cardiac repair. First, cardiac macrophages emerge as a major immune cell population exhibiting dynamic and conserved transcriptomic changes post-injury [15], transitioning from inflammatory to reparative states that stimulate cardiomyocyte proliferation and angiogenesis processes crucial for successful regeneration [16]. Second, neutrophils demonstrate conserved early activation profiles that diminish as inflammation resolves [17]. Third, cardiac fibroblasts regulate extracellular matrix dynamics, with regenerative species like zebrafish exhibiting transient, pro-repair fibroblast activation rather than persistent fibrosis [18, 19].

While these scRNA-seq studies have provided valuable insights into specific aspects of cardiac regeneration, our understanding remains fragmented across different injury models, time points, and technical platforms. A systematic, integrated approach across multiple independent datasets is therefore crucial for identifying conserved and injury-specific gene expression patterns, understanding temporal dynamics, and validating high-confidence therapeutic targets. Here, we address these gaps through a meta-analysis of three independent zebrafish heart scRNA-seq datasets, applying stringent inclusion criteria to minimize heterogeneity: adult zebrafish (4–18 months), cryoinjury model, overlapping timepoints (0–14 days post-injury), and a common single-cell capture platform (10X Chromium, GRCz11 genome alignment). By integrating 22 samples encompassing 77,375 high-quality cells across 26 transcriptionally distinct cell populations, we characterized cell-type-specific transcriptional responses to cardiac injury and mapped the temporal dynamics of key populations across the regenerative time course. This integrative approach provides a cell-resolved transcriptional resource for zebrafish heart regeneration, while distinguishing dataset-specific technical variation (including one transgenic reporter line, GSE159032) from biologically consistent signals.

## Materials and Methods

### 2.1 Data Acquisition and Pre-processing

Reporting of this study, including dataset identification, screening, and selection, followed the Preferred Reporting Items for Systematic Reviews and Meta-Analyses (PRISMA) 2020 guidelines [20] (**Fig 1**). A meta-analysis was performed on three independent zebrafish single-cell RNA sequencing (scRNA-seq) datasets (GSE227190, GSE159032, and GSE262689) obtained from the NCBI Gene Expression Omnibus. To ensure biological and technical comparability, inclusion criteria were restricted to studies utilizing the 10X Genomics Chromium platform and adult zebrafish hearts (∼1 year old) at 0, 1, 3, 7, and 14 days post-injury (dpi). Metadata, including batch ID, sample ID, injury status, age, sequencing platform, and associated literatures were summarized in **Table 1**. Processed gene-expression (count) matrices were obtained directly from GEO as deposited by the original studies. Each dataset had already been aligned to the GRCz11 reference genome by its original authors using the Cell Ranger versions. These deposited matrices were loaded in R with the Read10X function and converted into individual Seurat objects (Seurat v5.4.0) [21] to maintain a consistent downstream pipeline. Candidate datasets were identified by searching the NCBI Gene Expression Omnibus for *Danio rerio* cardiac single-cell and single-nucleus RNA-sequencing series (search date: 12 December 2026); the search returned 88 records, of which 16 duplicate super-series/sub-series records were removed, leaving 72 unique studies that were screened on title and metadata and assessed against the eligibility criteria above. Three datasets (GSE227190, GSE159032, GSE262689) met all criteria and were included (**Fig 1**). No a priori review protocol was registered or prepared for this study.

**Fig 1.**
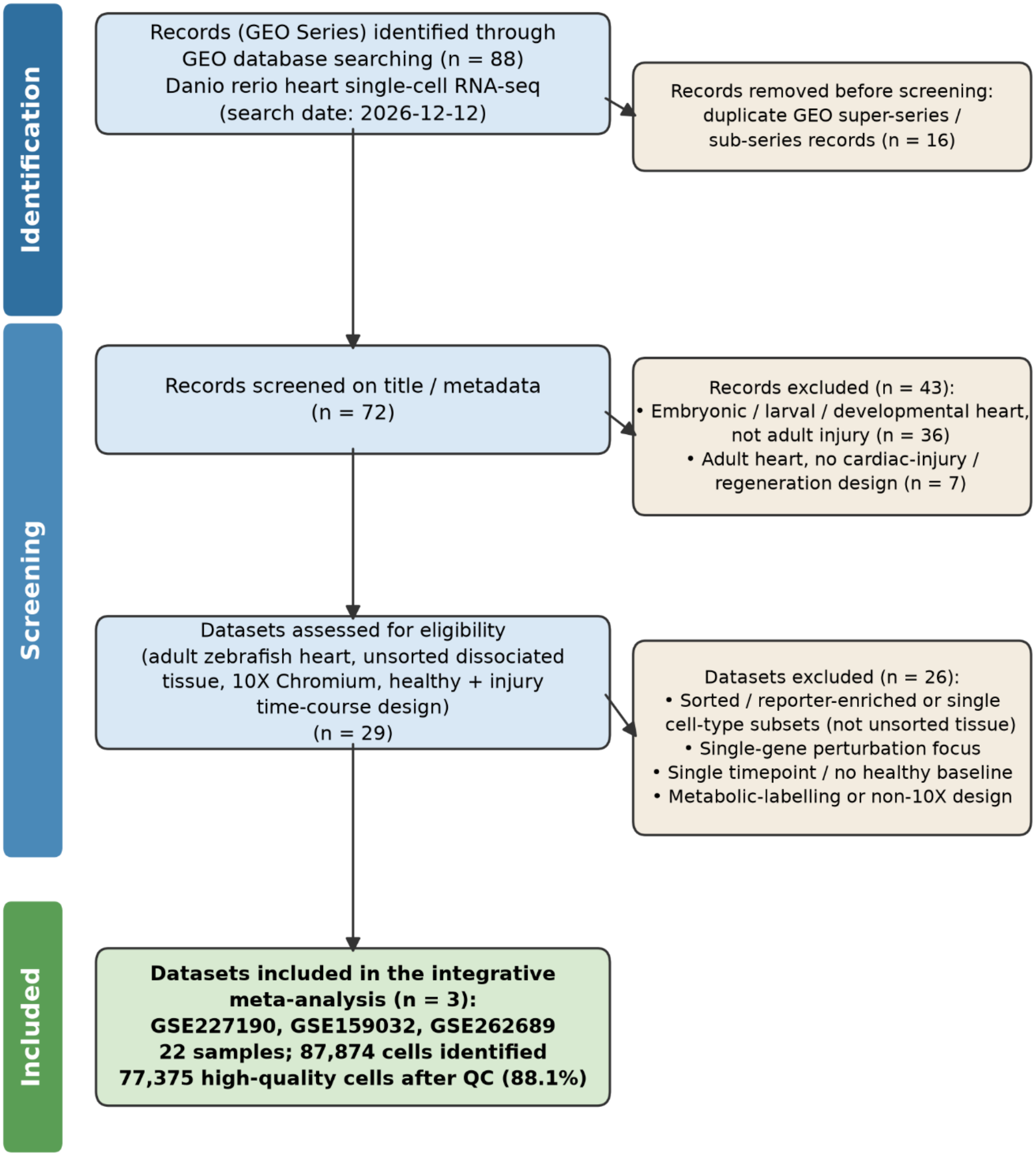
Identification and selection of zebrafish heart single-cell RNA-seq datasets. PRISMA 2020 flow diagram for the integrative meta-analysis. Candidate Gene Expression Omnibus (GEO) series were identified by database searching (n = 88); 16 duplicate GEO super-series/sub-series records were removed, leaving 72 unique studies screened on title and metadata. Datasets were then assessed against pre-specified eligibility criteria (whole adult zebrafish heart, 10X Genomics Chromium platform, and a healthy-versus-injury time-course design); three datasets (GSE227190, GSE159032, GSE262689) met all criteria and were included. The complete screening record for all 88 candidate GEO series, with per-record screening decisions, is provided in S1 Table.

**Table 1.**
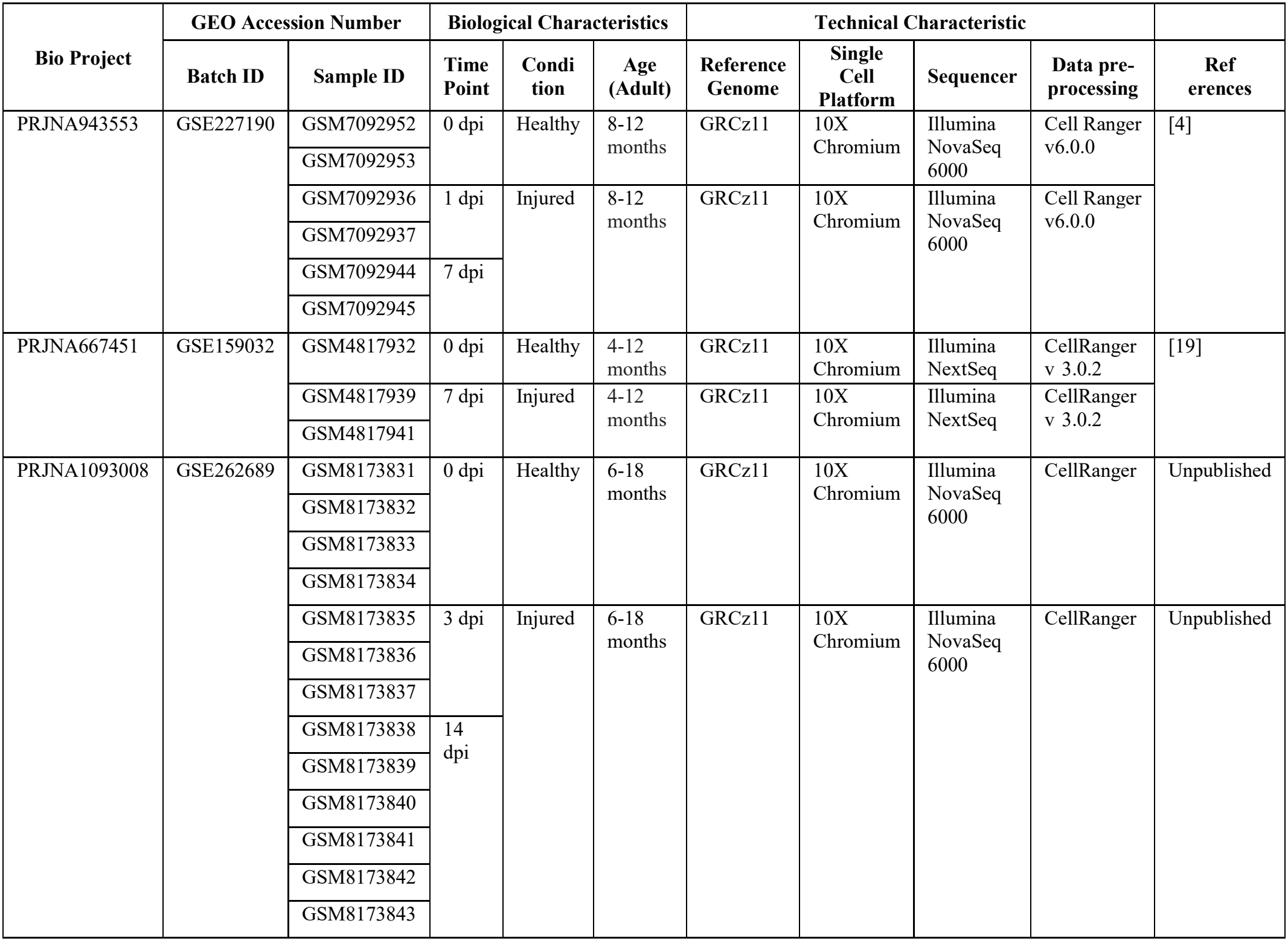
Summary of publicly available zebrafish scRNA-seq datasets used in heart regeneration meta-analysis. Full per-sample metadata are provided in S2 Table.

These three datasets were deliberately selected to minimize biological and technical heterogeneity rather than to maximize the number of datasets. They are the adult zebrafish whole-heart studies sharing the same reference genome (GRCz11), the same droplet-based capture platform (10X Genomics Chromium), and a comparable healthy-versus-injury regeneration time course, making their gene-expression measurements directly comparable after integration. Candidate datasets that profiled sorted or reporter-enriched cell populations, single-gene perturbations, embryonic or larval hearts, non-10X platforms, or that lacked a healthy baseline were excluded on these grounds (**Fig 1**), because their inclusion would introduce compositional and technical confounds not removable by batch correction. Residual technical differences among the retained datasets (sequencing instrument and Cell Ranger version) were addressed by per-sample SCTransform normalization, reciprocal-PCA integration, and pseudobulk differential expression with dataset modelled as a covariate (design ∼ Dataset + Condition).

### 2.2 Quality Control and Filtering

Gene expression matrices were loaded into R using the Read10X function and converted into individual Seurat objects (Seurat v5.4.0). Cellular quality metrics, including the number of detected genes (nFeature_RNA), total RNA counts (nCount_RNA), mitochondrial transcript percentage (percent.mt), and percentage of ribosomal transcripts (percent.ribo), were calculated for each sample using Seurat (v5.4.0) in R. During initial Seurat object creation, genes detected in fewer than 10 cells across a given sample were excluded to remove unreliably detected features. To ensure the removal of low-quality or stressed cells, we excluded cells with fewer than 200 or more than 3,500 detected genes. Total UMI count (nCount_RNA) was computed per cell but was not applied as a separate filtering threshold; the detected-gene filter (200–3,500) served as the cell-complexity criterion. A threshold of <30% mitochondrial gene expression was applied to accommodate the high metabolic activity and mitochondrial content characteristic of zebrafish cardiac tissue; this threshold follows precedent established in other single-cell meta-analyses of metabolically active, high-mitochondrial-content tissue, where the conventional 5% threshold was similarly deemed unsuitable [22]. Ribosomal transcript percentages were quantified for visualization but not used as an exclusion criterion. These QC metrics were visualized via violin plots to confirm the removal of outliers before downstream analysis.

### 2.3 Normalization, Integration, and Dimensionality Reduction

Quality-controlled data were normalized per sample using SCTransform [23] with the glmGamPoi method [24], regressing out mitochondrial content (percent.mt) to minimize technical variation; because canonical cardiomyocyte markers (*myl7*, *cmlc1*) and the full cell-type structure were recovered after normalization, this step removed predominantly technical mitochondrial variance rather than genuine cardiomyocyte metabolic signal. A total of 3,000 highly variable features were identified per dataset for downstream integration. A consensus set of 2,500 integration features was then selected using SelectIntegrationFeatures and prepared with PrepSCTIntegration, consistent with integration workflows applied in comparable single-cell meta-analyses [22]. Principal component analysis (PCA) was first performed on each dataset individually, and cross-dataset anchors were identified using Seurat’s reciprocal PCA (RPCA) workflow via FindIntegrationAnchors. RPCA was selected for its computational efficiency and conservative behavior when merging data from different experimental sources. Datasets were merged into a single unified object using IntegrateData, producing a batch-corrected integrated assay. PCA (50 components), UMAP embedding, and unsupervised clustering were subsequently performed on this integrated assay. A shared nearest neighbor (SNN) graph was constructed using FindNeighbors, and community detection was performed using the Louvain algorithm via FindClusters at a resolution of 0.5, yielding 26 transcriptionally distinct clusters. Clusters in which a single source dataset contributed disproportionately (>90% of cells) were flagged as potentially dataset-driven rather than representing a distinct biological population, following practice established for multi-source single-cell integration [22]. Clustering results were visualized using UMAP projections colored by cluster identity, dataset of origin, and injury condition.

### 2.4 Cluster marker identification, cell-type annotation, and marker visualization

Prior to marker gene identification, the integrated SCT model was re-corrected across all samples using PrepSCTFindMarkers which rescales the per-sample SCT models onto a common reference so that corrected expression values are directly comparable across samples; clustering was performed on the batch-corrected integrated assay, whereas marker and differential-expression testing used the SCT-corrected assay. Cluster-specific marker genes were identified with FindAllMarkers on the SCT assay, retaining only positive markers (only.pos = TRUE) with a minimum detection fraction of 25% (min.pct = 0.25) and a minimum average log2 fold-change threshold of 0.25 (logfc.threshold = 0.25); the top markers per cluster, ranked by average log2 fold-change, were used for annotation.

Cell-type identity was established using a hierarchical, triangulated evidence framework combining up to three independent lines of evidence, rather than requiring every cluster to pass through the same automated database match. (1) Firstly, canonical marker genes, referenced against published zebrafish cardiac and haematopoietic single-cell atlases (e.g., cardiomyocytes: *myl7*, *cmlc1*, *actc1a*; epicardial cells: *tcf21, tbx18*; macrophages: *c1qa/b/c*, *marco*; neutrophils: *mpx*, *lyz*; erythroid cells: *hbaa2*, *hbba1/2*; lymphatic endothelial cells: *lyve1a/b*), were applied as the primary evidence for all clusters and were sufficient to resolve clusters with unambiguous, textbook marker profiles (14 of 26 clusters). (2) Secondly, for clusters whose marker profiles were ambiguous or overlapped between related lineages, marker gene lists were additionally queried against the CellKb knowledgebase (https://www.cellkb.com), a curated reference of cell-type signatures drawn from previously published, validated datasets, to obtain a quantitative, ranked cell-type score (7 of 26 clusters). (3) Thirdly, marker genes were manually cross-referenced against primary literature describing zebrafish blood-lineage and cardiac cell populations (4 of 26 clusters); these calls are reported at lower confidence and explicitly flagged as such in **S3 Table**. One cluster (cluster 7) showed a mitochondrial-high, low-complexity marker profile consistent with stressed or low-quality cells rather than a distinct cell type and was excluded from cell-type-specific interpretation.

To visually confirm the cluster identities established above, canonical marker gene expression was additionally projected onto the UMAP embedding. Raw RNA-assay counts were joined across the per-sample layers retained from the Seurat v5 integration workflow (SeuratObject::JoinLayers) and log-normalized (Seurat::NormalizeData, default parameters). For each of eight major cell types (Cardiomyocytes, Endocardial cell, Epicardial cells, Macrophages, Fibroblasts, T cells, Neutrophils, Perivascular cell), the two most specific canonical marker genes were visualized as UMAP FeaturePlots (Seurat::FeaturePlot, cells expressing the gene plotted on top via order = TRUE), arranged in a 4-column, panel-lettered grid. For each sample (GSM), the proportion of cells assigned to each of the 26 clusters was computed from the integrated clustering (integrated_snn_res.0.5) as a percentage of that sample’s total cells. Composition was visualized as a heatmap (cell types in rows, samples in columns) annotated by injury condition, source dataset (GSE) and days post-injury (dpi). Composition is reported descriptively; no formal differential-abundance test was applied.

### 2.5 Differential Expression Analysis

Differential expression were computed via pseudobulk aggregation rather than per-cell testing, to avoid pseudoreplication inherent to treating individual cells as independent statistical units. For each cell-type cluster (excluding cluster 7, the low-quality/mitochondrial-high population), raw RNA-assay counts (not the SCT-corrected or integrated assay, which are not appropriate inputs for count-based differential expression) were summed across all cells belonging to the same sample (GSM) x cluster combination, after joining the per-sample RNA-assay layers retained from the Seurat v5 merge/integration workflow. Pseudobulk samples representing fewer than 10 contributing cells were discarded (355 of 471 possible sample × cluster combinations retained; the nominal maximum is 22 samples × 25 clusters = 550, but only 471 sample–cluster combinations actually contained cells, as not every cluster was present in every sample). Differential expression between Injured and Healthy conditions was then attempted for each of the 25 clusters retained after excluding the low-quality cluster 7, using DESeq2 [25], with design ∼ Dataset + Condition when at least one dataset contributed pseudobulk samples for both conditions, falling back to ∼ Condition for clusters confounded with a single contributing dataset (documented per cluster in **S4 Table**); one cluster (cluster 23, Erythroid cells) was excluded from testing because, after the 10-cell filter, only Injured-condition pseudobulk samples survived; its sole Healthy-condition replicate (7 cells) fell below the 10-cell threshold and was discarded, leaving no Healthy-condition comparator. Genes with padj undefined reflect DESeq2’s standard independent filtering of low mean-count genes and are not a data-quality failure. Genes with the mitochondrial (mt-) or ribosomal-protein (rps/rpl) prefix showed an elevated rate of nominal statistical significance relative to the overall tested gene set (7.4% and 6.6%, respectively, versus 4.0% background), with at least one cluster showing hits of these gene classes shifting uniformly in one direction a pattern consistent with a compositional or library-normalization artifact rather than gene-specific regulation in that cluster. These two gene classes were therefore flagged in the full differential expression results table (**S4 Table**, gene_class column) and excluded from the primary/headline differential expression interpretation and from the gene universe used for functional enrichment below.

### 2.6 Functional Enrichment Analysis

Gene Ontology (Biological Process) and KEGG pathway over-representation analyses were performed independently for each cell-type cluster, rather than on a single pooled gene list, utilizing the clusterProfiler R package [26]. For each cluster, both up-regulated and down-regulated gene sets (DESeq2 adjusted p < 0.05, excluding mitochondrial and ribosomal-protein genes) were independently assessed against a shared background gene universe. This universe comprised all genes that satisfied DESeq2’s expression filter in at least one cluster. Gene symbols were mapped to NCBI Entrez identifiers using the org.Dr.eg.db zebrafish annotation package [27] (clusterProfiler::bitr). Genes lacking an unambiguous Entrez mapping were excluded from enrichment testing but retained in the differential-expression results. Clusters contributing fewer than five mapped genes in a given direction were not subjected to enrichment testing for that direction. GO BP enrichment employed enrichGO, while KEGG enrichment used enrichKEGG with the zebrafish organism code ’dre’ [28, 29]. These two databases were analyzed and are reported independently. Enrichment significance was determined using the Benjamini-Hochberg procedure (adjusted p < 0.05, q < 0.2).

### 2.7 Pseudotime Trajectory Inference

To model the dynamic transcriptional states of cardiac cell populations during regeneration, annotated cell populations were extracted from the integrated Seurat object and analyzed using Monocle3 [30]. RNA-assay layers were joined across samples (SeuratObject::JoinLayers) and log-normalized once on the complete object prior to subsetting. Trajectory analysis was restricted to resident cardiac cell types central to the regenerative response, rather than to the most abundant populations. Abundant blood-derived erythroid and erythroid-thrombocyte-progenitor clusters, incidentally captured during whole-heart dissociation, were treated as background and excluded from analysis. For each selected cell type containing at least 50 cells: cardiomyocytes (clusters 2 and 5; n = 11,938), endocardial cells (clusters 0, 8, and 12; n = 18,879), epicardial cells (clusters 3 and 22; n = 7,036), fibroblasts (cluster 19; n = 876), and macrophages (cluster 6; n = 3,936), the corresponding subset was converted into a Monocle3 CellDataSet using SeuratWrappers::as_cell_data_set, reusing the integrated UMAP embedding. Trajectories were inferred with learn_graph() after cluster_cells(). Pseudotime ordering was rooted at the 0 dpi (uninjured, healthy) time point by designating all 0 dpi cells of each subset as root cells for order_cells(). The resulting continuum was visualized as pseudotime-colored UMAP embeddings, and per-cell pseudotime values were exported with their dpi and condition labels for quantitative comparison across the 0, 1, 3, 7, and 14 dpi time points.

## Results

### 3.1 Quality control and dataset integration

Three independent zebrafish heart scRNA-seq datasets (GSE227190/PRJNA943553, GSE159032/PRJNA667451, GSE262689/PRJNA1093008) encompassing a total of 87,874 cells across 22 samples were subjected to quality control filtering. Following filtering, 77,375 high-quality cells were retained (88.1% retention), exhibiting a mean of 527–1,340 detected genes and 2,681–9,859 transcript counts per cell across samples. Post-filtering mitochondrial gene percentages ranged from 1.40–16.14% and ribosomal gene proportions from 14.44–25.76% across all samples (**Table 2**). Batch-level QC metrics were visualized using violin plots before and after filtering for all three datasets (**Fig 2**). The detected-gene and mitochondrial distributions tightened toward expected ranges with fewer outliers; ribosomal proportions, reported for transparency but not used as a filter, changed only as a consequence of removing low-quality cells.

**Fig 2.**
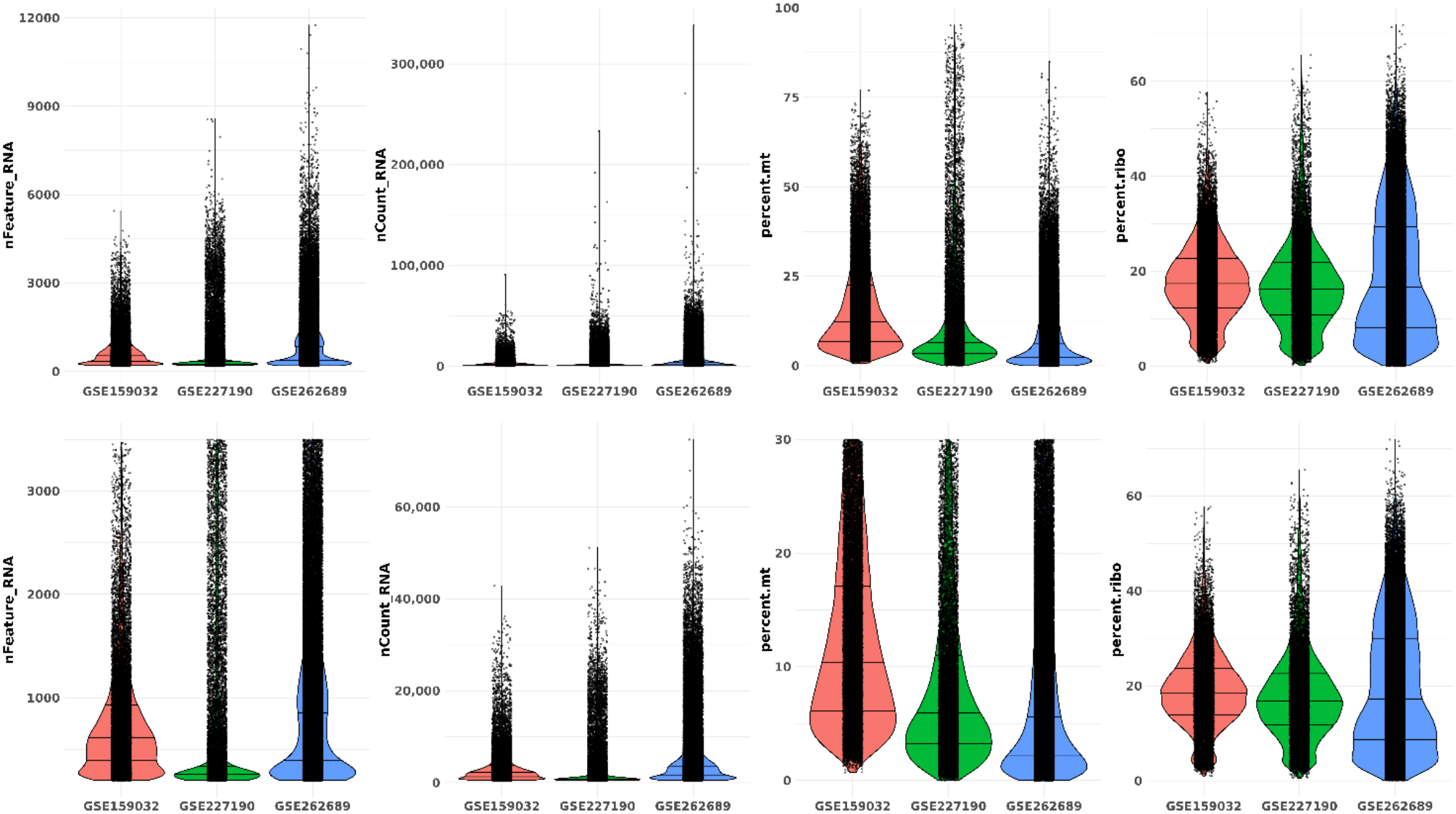
Batch-level quality control assessment for single-cell RNA sequencing datasets GSE159032, GSE227190, and GSE262689. Violin plots display distributions of four key metrics before (top row) and after (bottom row) QC filtering: number of detected genes per cell (nFeature_RNA), total RNA count per cell (nCount_RNA), percentage of transcripts mapping to mitochondrial genes (percent.mt), and percentage mapping to ribosomal genes (percent.ribo).

**Table 2.** QC metrics, before and after filtering low-quality cells.

|  | **Bio Project** | **GEO Accession Number** |  | **Number of cells** | **Mean number of features per cell** | **Mean number of counts per cell** | **% mitochondrial genes** | **% ribosomal genes** |
|  |  | **Batch ID** | **Sample ID** |  |  |  |  |  |
|---|---|---|---|---|---|---|---|---|
| Before filtering | PRJNA943553 | GSE227190 | GSM7092936 | 3143 | 1038.16 | 6006.47 | 11.14 | 16.54 |
|  |  |  | GSM7092937 | 3255 | 1068.41 | 6824.61 | 8.4 | 17.37 |
|  |  |  | GSM7092944 | 3047 | 616.03 | 3923.91 | 15.41 | 16.66 |
|  |  |  | GSM7092945 | 1844 | 681.58 | 4282.84 | 16.16 | 18.08 |
|  |  |  | GSM7092952 | 2195 | 671.15 | 4845.91 | 12.58 | 16.74 |
|  |  |  | GSM7092953 | 2134 | 739.09 | 5887.3 | 11.74 | 17.58 |
|  | PRJNA667451 | GSE159032 | GSM4817932 | 4768 | 606.72 | 2487.21 | 16.49 | 16.81 |
|  |  |  | GSM4817939 | 11071 | 737.59 | 3403.54 | 17.96 | 19.11 |
|  |  |  | GSM4817941 | 7258 | 668.07 | 3053.91 | 13.7 | 16.53 |
|  | PRJNA1093008 | GSE262689 | GSM8173831 | 2734 | 983.25 | 7367.32 | 20.16 | 18.47 |
|  |  |  | GSM8173832 | 5373 | 812.62 | 5217.97 | 19.1 | 19.23 |
|  |  |  | GSM8173833 | 2889 | 1330.9 | 9384.89 | 2.72 | 14.74 |
|  |  |  | GSM8173834 | 3321 | 1551.14 | 13224.67 | 1.42 | 21 |
|  |  |  | GSM8173835 | 3162 | 1680.32 | 10894.24 | 6.9 | 23.4 |
|  |  |  | GSM8173836 | 3710 | 1085.14 | 7946.54 | 9.98 | 16.88 |
|  |  |  | GSM8173837 | 3389 | 845.09 | 6549.31 | 4.56 | 15.09 |
|  |  |  | GSM8173838 | 2980 | 715.8 | 4292.56 | 9 | 15.84 |
|  |  |  | GSM8173839 | 5003 | 1017.9 | 6793.32 | 6.8 | 19.97 |
|  |  |  | GSM8173840 | 5581 | 1014.82 | 7147.99 | 5.42 | 16.59 |
|  |  |  | GSM8173841 | 6161 | 1338.42 | 9125.05 | 11.03 | 24.61 |
|  |  |  | GSM8173842 | 3123 | 1139.9 | 6214 | 9.38 | 23.05 |
|  |  |  | GSM8173843 | 1733 | 641.63 | 3710.26 | 11.75 | 16.09 |
| After filtering | PRJNA943553 | GSE227190 | GSM7092936 | 2581 | 752.79 | 3664.16 | 8.19 | 17.02 |
|  |  |  | GSM7092937 | 2705 | 663.25 | 3216.45 | 6.45 | 17.55 |
|  |  |  | GSM7092944 | 2556 | 644.93 | 4006.12 | 9.77 | 17.97 |
|  |  |  | GSM7092945 | 1493 | 731.05 | 4511.71 | 9.33 | 20.01 |
|  |  |  | GSM7092952 | 1873 | 622.47 | 4060.89 | 7.28 | 17.82 |
|  |  |  | GSM7092953 | 1849 | 673.97 | 4897.92 | 7.58 | 18.51 |
|  | PRJNA667451 | GSE159032 | GSM4817932 | 4141 | 649.14 | 2681.34 | 12.93 | 17.81 |
|  |  |  | GSM4817939 | 8859 | 815.35 | 3675.98 | 12.36 | 20.95 |
|  |  |  | GSM4817941 | 6606 | 695.69 | 3122.71 | 11.36 | 17.17 |
|  | PRJNA1093008 | GSE262689 | GSM8173831 | 2011 | 1149.42 | 8153.91 | 13.42 | 21.79 |
|  |  |  | GSM8173832 | 4624 | 860.99 | 5235.15 | 16.14 | 21.15 |
|  |  |  | GSM8173833 | 2771 | 1212.08 | 7899.6 | 2.67 | 14.55 |
|  |  |  | GSM8173834 | 3011 | 1304.49 | 9858.86 | 1.4 | 21.05 |
|  |  |  | GSM8173835 | 2755 | 1339.7 | 8012.77 | 6.49 | 23.26 |
|  |  |  | GSM8173836 | 3091 | 767.34 | 4251.34 | 7.56 | 17.34 |
|  |  |  | GSM8173837 | 3078 | 527.01 | 3331.38 | 3.89 | 14.44 |
|  |  |  | GSM8173838 | 2936 | 702.23 | 4159.75 | 8.86 | 15.9 |
|  |  |  | GSM8173839 | 4892 | 978.35 | 6397.88 | 6.63 | 20.09 |
|  |  |  | GSM8173840 | 5444 | 957.18 | 6616.32 | 5.31 | 16.63 |
|  |  |  | GSM8173841 | 5554 | 1259.45 | 8000.46 | 9.36 | 25.76 |
|  |  |  | GSM8173842 | 2962 | 1101.48 | 5720.42 | 8.69 | 23.53 |
|  |  |  | GSM8173843 | 1583 | 589.37 | 2921.9 | 10.39 | 16.68 |

### 3.2 Single-cell landscape and cell-type annotation of the integrated zebrafish heart

Integration of 77,375 high-quality cells using Reciprocal-PCA, followed by Louvain clustering (resolution 0.5), resulted in 26 transcriptionally distinct clusters (**Fig 3A**). These clusters exhibited robust mixing across the three source datasets (**Fig 3C**) and the five injury time points (**Fig 3D**), indicating successful batch effect removal without compromising genuine cell-type distinctions. Cell-type identity was assigned to each cluster through a hierarchical, triangulated evidence framework, incorporating canonical markers, CellKb database queries, and cross-referencing with primary literature. The resulting annotations are summarized in **Table 3**.

**Fig 3.**
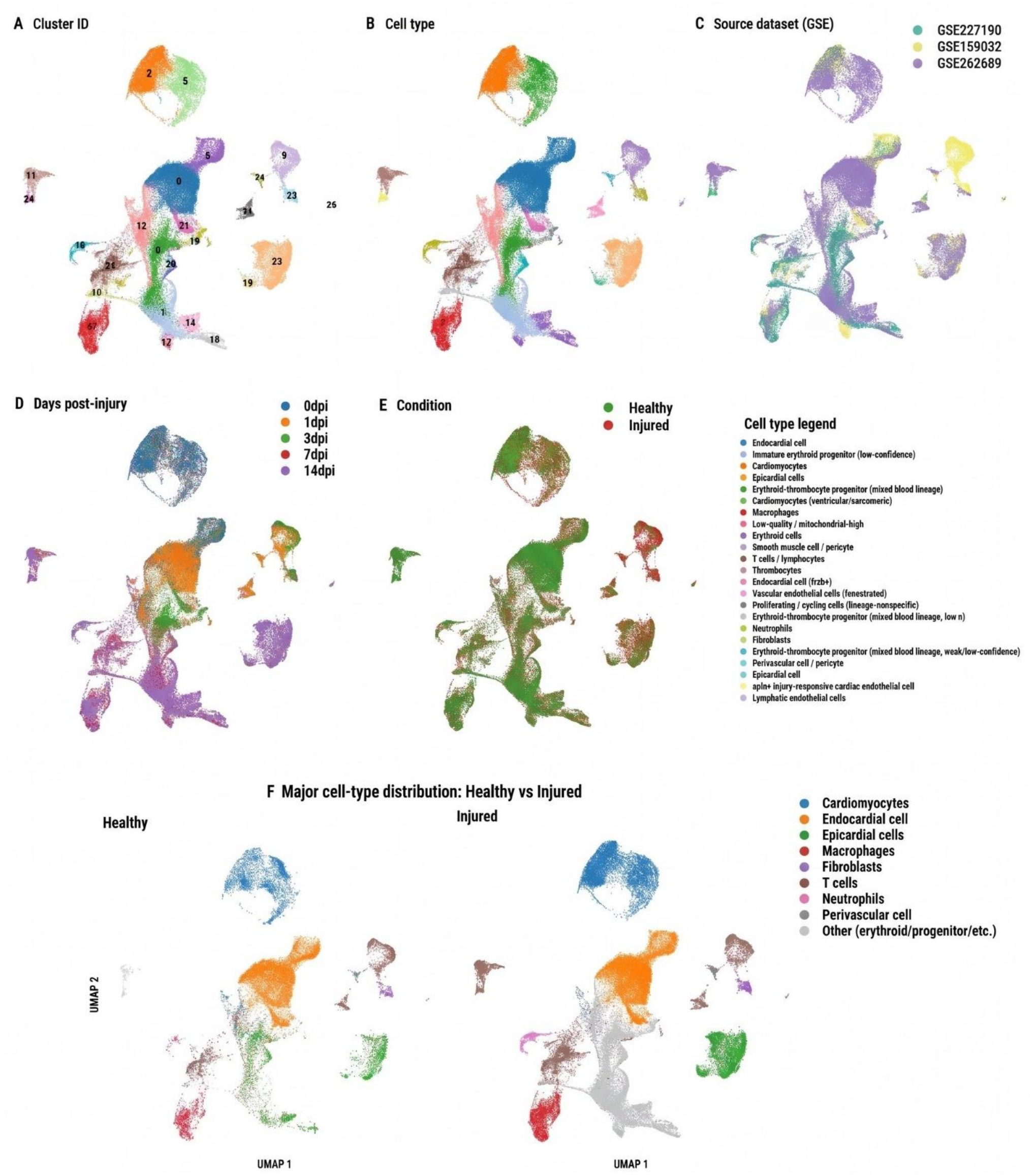
Integrated clustering overview and condition-resolved cell-type distribution. UMAP embedding of all 77,375 integrated cells from three zebrafish heart injury scRNA-seq datasets, colored by **(A)** cluster identity (26 clusters, numbered), **(B)** annotated cell type, **(C)** source dataset (GSE), **(D)** days post-injury (dpi), and **(E)** injury condition (Healthy/Injured); cell-type color key for panel B is shown at right. Clusters mix well across datasets **(C)** and time points **(D)**, indicating that reciprocal-PCA integration removed batch-specific structure while preserving genuine cell-type differences. **(F)** UMAP embedding split by condition, highlighting eight canonical, unambiguously annotated cardiac cell types (cardiomyocytes, endocardial cells, epicardial cells, macrophages, fibroblasts, T cells, neutrophils, perivascular cells); remaining populations, including more numerous but less specifically cardiac cell types such as erythroid and blood-lineage progenitors (n = 30,251 cells), are shown in grey as background context.

**Table 3.** Cell-type composition and marker genes of the integrated zebrafish heart atlas.

| **Cluster** | **Cell type** | **N cells** | **% of total** | **Top marker genes** | **Reference** |
|---|---|---|---|---|---|
| 0 | Endocardial cell (Notch-active; notch1b+/efnb2b+) | 13870 | 17.93 | *f8*, *efnb2b*, *notch1b*, *gpd1b* | - |
| 1 | Immature erythroid progenitor | 7762 | 10.03 | *tfr1a, epb41b, mbnl1* | - |
| 2 | Cardiomyocytes | 6813 | 8.81 | *myl7, cmlc1, actc1a, ak1, gamt, fabp3* | [19] |
| 3 | Epicardial cells | 6457 | 8.35 | *tcf21, tbx18, dpt, hapln1a, sostdc1a* | [19] |
| 4 | Erythroid-thrombocyte progenitor (mixed blood lineage) | 5685 | 7.35 | *gp9*, *hbba1-1, hemgn, alas2* | - |
| 5 | Cardiomyocytes (ventricular/sarcomeric) | 5125 | 6.62 | *ttn.1, ttn.2, ryr2b, myom1b, myh7l* | - |
| 6 | Macrophages | 3936 | 5.09 | *c1qa, c1qb*, *c1qc, marco, mfap4* | [19] |
| 7 | Low-quality / mitochondrial-high | 3812 | 4.93 | *mt-atp8, mt-nd1, mt-nd3, mt-nd4l, mt-nd5, mt-co1* | - |
| 8 | Endocardial cell (flow-responsive; *klf2b*+/*nppc*+) | 3696 | 4.78 | *nppc, klf2b, fosl1a, mycb, jdp2b* | [19] |
| 9 | Smooth muscle cell / pericyte | 2985 | 3.86 | *acta2, rgs5a, lmod1b, kng1* | [19] |
| 10 | T cells/lymphocytes | 2890 | 3.74 | *ptprc (CD45), ccr9a, cxcr4b, coro1a* | - |
| 11 | Thrombocytes | 2131 | 2.75 | *itga2b, itgb3b, mpl* | - |
| 12 | Endocardial cell (hemostatic/immune-associated; vwf+/cfd+) | 1313 | 1.70 | *vwf, edn2, frzb+, cfd* | - |
| 13 | Erythroid cells | 1246 | 1.61 | *hbaa1, hbaa2, hbba1, hbba2, cahz* | - |
| 14 | Vascular endothelial cells (fenestrated) | 1222 | 1.58 | *plvapa, plvapb, cxcl12b* | [19] |
| 15 | Erythroid cells | 1212 | 1.57 | *hbaa1, hbaa2, hbba1, hbba2, cahz* | - |
| 16 | Proliferating / cycling cells (lineage-nonspecific) | 1043 | 1.35 | *hmgn2, hmgb2b, hmga1a, tubb2b, tuba8l* | [19] |
| 17 | Erythroid-thrombocyte progenitor (mixed blood lineage) | 1023 | 1.32 | *gp9, hbba1-1, epb41b* | - |
| 18 | Neutrophils | 926 | 1.20 | *mpx, lyz, npsn, mmp13a-1* | [19] |
| 19 | Fibroblasts | 876 | 1.13 | *rspo1, ptx3a, tnfaip6, angptl7* | [30] |
| 20 | Erythroid-thrombocyte progenitor (mixed blood lineage) | 865 | 1.12 | *gp9, hemgn, alas2* | - |
| 21 | Perivascular cell/pericyte | 643 | 0.83 | *plp1b, pdgfrb, rgs4, agtr2* | [19] |
| 22 | Epicardial cell | 579 | 0.75 | *endouc, s100a10a, cldnc, adh8a* | [19] |
| 23 | Erythroid cells | 560 | 0.72 | *hbaa2, hbba2, hbba1-1, cahz* | - |
| 24 | apln+ injury-responsive cardiac endothelial cell | 501 | 0.65 | *sele, apln, il11b, hbegfb* | - |
| 25 | Lymphatic endothelial cells | 204 | 0.26 | *lyve1a, lyve1b, cldn11a, cxcl12a* | [19] |

One cluster (cluster 7; 4.93% of cells) displayed a mitochondrial-high, low-complexity profile consistent with stressed or low-quality cells and was consequently excluded from biological interpretation, leaving 25 interpretable populations. When pooled across all samples, the endocardium emerged as the largest single lineage, comprising three transcriptionally distinct subpopulations (clusters 0, 8, and 12) that collectively accounted for 24.4% of all cells (18,879 cells). These subpopulations included a Notch-active population (notch1b+/efnb2b+, 17.9%), a flow-responsive population (klf2b+/nppc+, 4.8%, consistent with KLF2’s role as a shear-stress-responsive endothelial transcription factor), and a smaller hemostatic/immune-associated population (vwf+/cfd+, 1.7%). Cardiomyocytes constituted the second-largest lineage (clusters 2 and 5; 15.4% combined, 11,938 cells), while epicardial cells represented 9.1% (clusters 3 and 22). Erythroid and blood-lineage progenitor populations were collectively substantial, spanning seven clusters and 23.7% of all cells (18,353 cells), which is expected given the whole-heart dissociation methodology capturing circulating and resident blood cells alongside cardiac tissue. The remaining clusters represented discrete immune, stromal, and vascular populations at lower frequencies, including macrophages (5.1%), T cells/lymphocytes (3.7%), smooth muscle/pericytes (3.9%), thrombocytes (2.8%), fibroblasts, neutrophils, perivascular cells, fenestrated vascular endothelium, lymphatic endothelium, proliferating/cycling cells, and an apln+ injury-responsive endothelial population. Of the 25 interpretable clusters, 12 are supported by at least one gene-level literature citation (**Table 3**). Two clusters, fenestrated vascular endothelial cells (cluster 14) and the apln+ injury-responsive endothelial population (cluster 24), currently lack a verified citation for their complete marker set and are flagged accordingly.

Direct comparison of the eight canonical cardiac cell types between healthy and injured hearts (**Fig 3F**) revealed that cardiomyocyte, endocardial, and epicardial populations occupied broadly overlapping UMAP territories under both conditions. This overlap suggests that injury does not induce a clearly separated new transcriptional state for these lineages at this resolution, although UMAP proximity is suggestive rather than definitive. However, their relative abundances did shift with injury: the endocardial-cell proportion decreased in injured hearts (from 36.6% of healthy cells to 20.1% of injured cells), while the epicardial-cell proportion increased (from 6.2% to 10.1%). The immune compartment demonstrated a consistent proportional increase after injury, with macrophages rising from 3.2% to 5.7% of cells, T cells from 2.8% to 4.1%, and neutrophils from 0.2% to 1.5%, consistent with inflammatory infiltration during zebrafish heart regeneration. These condition-level proportions are descriptive; formal differential-abundance testing was not applied.

### 3.3 Canonical marker expression validates the integrated cell-type annotation

To confirm the preservation of cell-type annotations (**Table 3**) following cross-dataset integration, the two most specific canonical markers for each of eight major cell types were projected onto the integrated UMAP embedding **(Fig 4A-P**). For each cell type, both markers consistently co-localized within the anticipated cluster territory. These included cardiomyocytes (*myl7*, *cmlc1*), endocardial cells (*f8*, *notch1b*), epicardial cells (*tcf21*, *tbx18*), macrophages (*c1qa*, *marco*), fibroblasts (*rspo1*, *ptx3a*), T cells/lymphocytes (*ptprc*, *ccr9a*), neutrophils (*mpx*, *lyz*), and perivascular cells/pericytes (*pdgfrb*, *rgs4*). The observed concordance of each marker pair within a single UMAP region, despite the three datasets originating from distinct sequencing runs, indicates that batch integration successfully retained biologically coherent cell populations without introducing dataset-driven artifacts. As anticipated, the pan-leukocyte marker *ptprc*(*cd45*) labeled the broader immune compartment, while *ccr9a* provided the T-cell-restricted signal, collectively supporting the lymphoid identity of that cluster.

**Fig 4.**
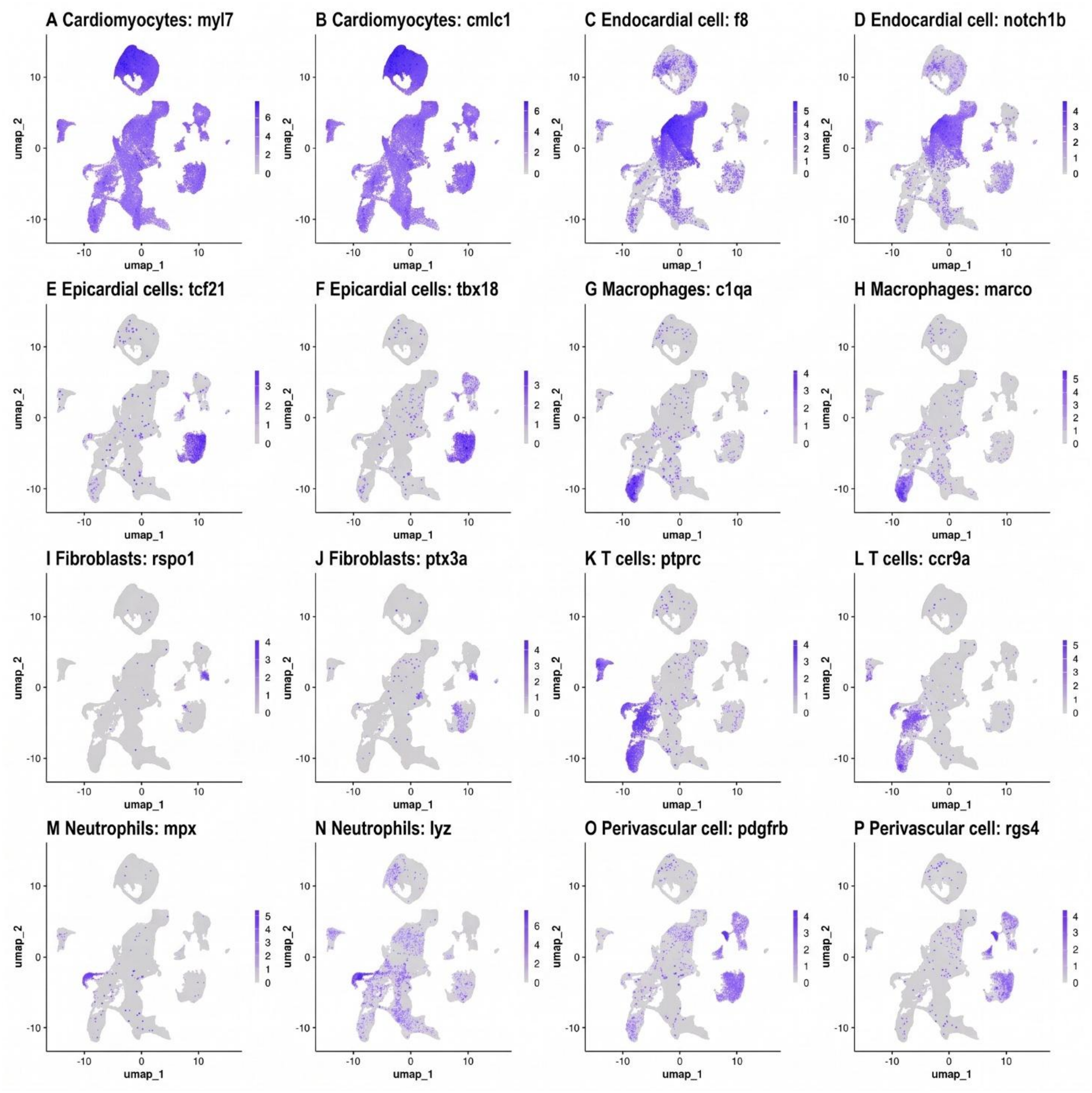
Canonical marker expression confirms cell-type identities on the integrated UMAP. UMAP projection of all 77,375 integrated cells, colored by log-normalized expression of two canonical markers for each of eight major cardiac cell types (**A-P**; two panels per cell type). Color encodes log-normalized expression (Seurat::FeaturePlot, data slot; cells expressing the gene plotted on top via order = TRUE); grey indicates no detected expression. Panels: (**A, B**) cardiomyocytes (myl7, cmlc1); (**C, D**) endocardial cells (*f8, notch1b*); (**E, F**) epicardial cells (*tcf21*, *tbx18*); (**G, H**) macrophages (*c1qa*, *marco*); (**I, J**) fibroblasts (*rspo1*, *ptx3a*); (**K, L**) T cells/lymphocytes (*ptprc*, *ccr9a*); (**M, N**) neutrophils (*mpx*, *lyz*); (**O, P**) perivascular cells/pericytes (*pdgfrb*, *rgs4*). ptprc (CD45) is a pan-leukocyte marker and labels the broader immune compartment; *ccr9a* is the T-cell-restricted marker.

### 3.4 Cell-type composition across datasets and injury time points, and injury-responsive differential expression

To examine how cell-type composition varied across individual samples and the injury time course, the proportion of cells assigned to each cluster within each sample was visualized as a per-sample heatmap (**Fig 5**). The observed compositional patterns generally aligned across the three datasets, supporting successful data integration. Furthermore, this visualization resolved condition-associated shifts previously described (3.2) at the individual sample level. Specifically, an increase in the macrophage fraction and a decrease in the endocardial fraction were consistently observed in injured samples compared to healthy samples throughout the time course. Given the limited sample size (7 healthy and 15 injured samples) and their uneven distribution across the three datasets, these compositional patterns are presented descriptively and were not subjected to formal differential-abundance testing. Therefore, these observations should be interpreted as trends rather than statistically established shifts.

**Fig 5.**
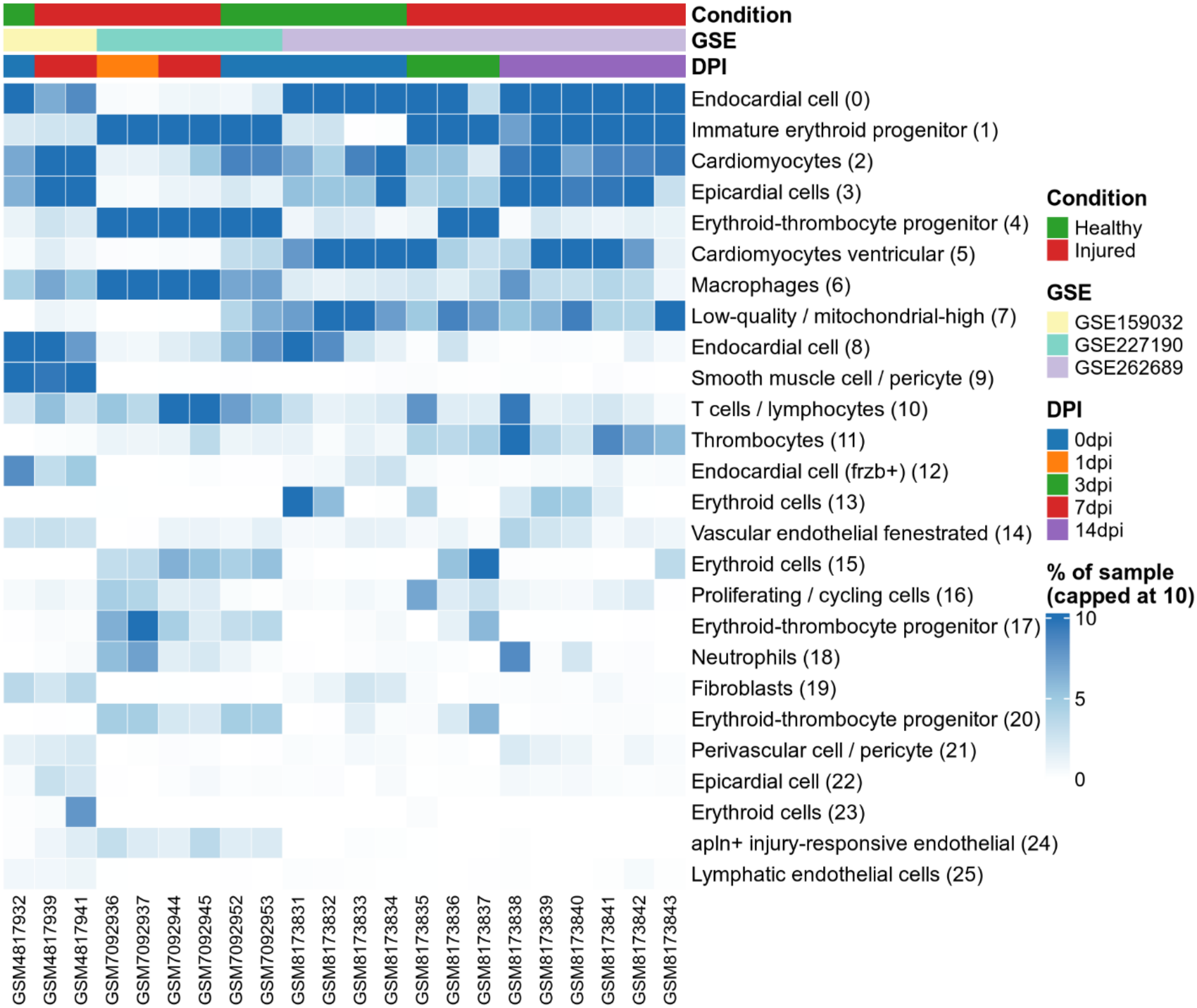
Cell-type composition per sample across the three integrated datasets. Heatmap of the percentage of each sample’s cells assigned to each of the 26 clusters (rows: cell type with cluster ID; columns: the 22 GSM samples). Color encodes the percentage of the sample’s cells (column-normalized to 100%). Top bars annotate injury condition (Healthy/Injured), source dataset (GSE) and days post-injury (dpi). Cluster 7 is the low-quality/mitochondrial-high population retained here for completeness but excluded from biological interpretation. Composition is descriptive; no differential-abundance test was applied.

To identify injury-responsive genes within each cell type while accounting for pseudoreplication, differential expression between injured and healthy conditions was computed by pseudobulk aggregation and DESeq2, independently for each cluster. Pseudobulk samples with fewer than 10 contributing cells were excluded, retaining 355 of 471 possible sample-by-cluster combinations (the nominal maximum is 22 samples × 25 clusters = 550; many combinations were empty due to the absence of a cluster in a given sample). This process yielded testable injured-versus-healthy contrasts for 24 clusters (cluster 7 was excluded due to low quality, and cluster 23 was excluded due to the lack of a surviving healthy replicate). At an adjusted p-value < 0.05, and after excluding mitochondrial and ribosomal-protein genes, a total of 3,329 significant differentially expressed genes (DEGs) were identified across all clusters, counted as gene–cluster pairs (a gene significant in multiple clusters is counted once per cluster; 1,521 up-regulated and 1,808 down-regulated). The number of DEGs varied considerably by cell type. The stromal and endocardial compartments exhibited the highest transcriptional responsiveness, with epicardial cells (cluster 3; 768 DEGs), the Notch-active endocardial cluster (cluster 0; 599), and ventricular/sarcomeric cardiomyocytes (cluster 5; 415) showing the most changes, followed by macrophages (cluster 6; 271) and erythroid cells (cluster 13; 223). Complete per-cluster DEG counts and gene-level DESeq2 statistics (baseMean, log2 fold-change, adjusted p-value for every gene and cluster) are provided in **S4 Table.**

### 3.5 Cell-type-specific functional enrichment of injury-responsive genes

To interpret differentially expressed genes (DEGs) in a cell-type-resolved manner, Gene Ontology (GO) Biological Process (BP) and KEGG pathway enrichment analyses were conducted separately for up- and down-regulated gene sets within each cluster and are reported independently (**Fig 6**). The enrichment analyses revealed coherent, lineage-appropriate programs rather than a singular tissue-wide injury signature, supporting the conclusion that the regenerative response is partitioned across cell types. The most prominent and reproducible signal was a shared extracellular matrix (ECM) program within the stromal compartment (**Fig 6A-B**). Epicardial cells exhibited highly significant upregulation of extracellular matrix organization (GO BP, adjusted p = 6.9 × 10⁻¹⁵; 27 genes) and, at the pathway level, protein processing in the endoplasmic reticulum (KEGG, adjusted p = 2.0 × 10⁻⁶; 22 genes), alongside ECM-receptor interaction. The same ECM program was independently enriched in perivascular cells/pericytes (ECM-receptor interaction, adjusted p = 1.2 × 10⁻⁴; focal adhesion and integrin signaling) and, metabolically, in fibroblasts (xenobiotic and glutathione metabolism, adjusted p = 3.5 × 10⁻⁴). The convergence of three distinct stromal populations on ECM deposition and remodeling, reproducibly across the three integrated datasets, identifies this as the principal injury-response program recovered by the meta-analysis.

**Fig 6.**
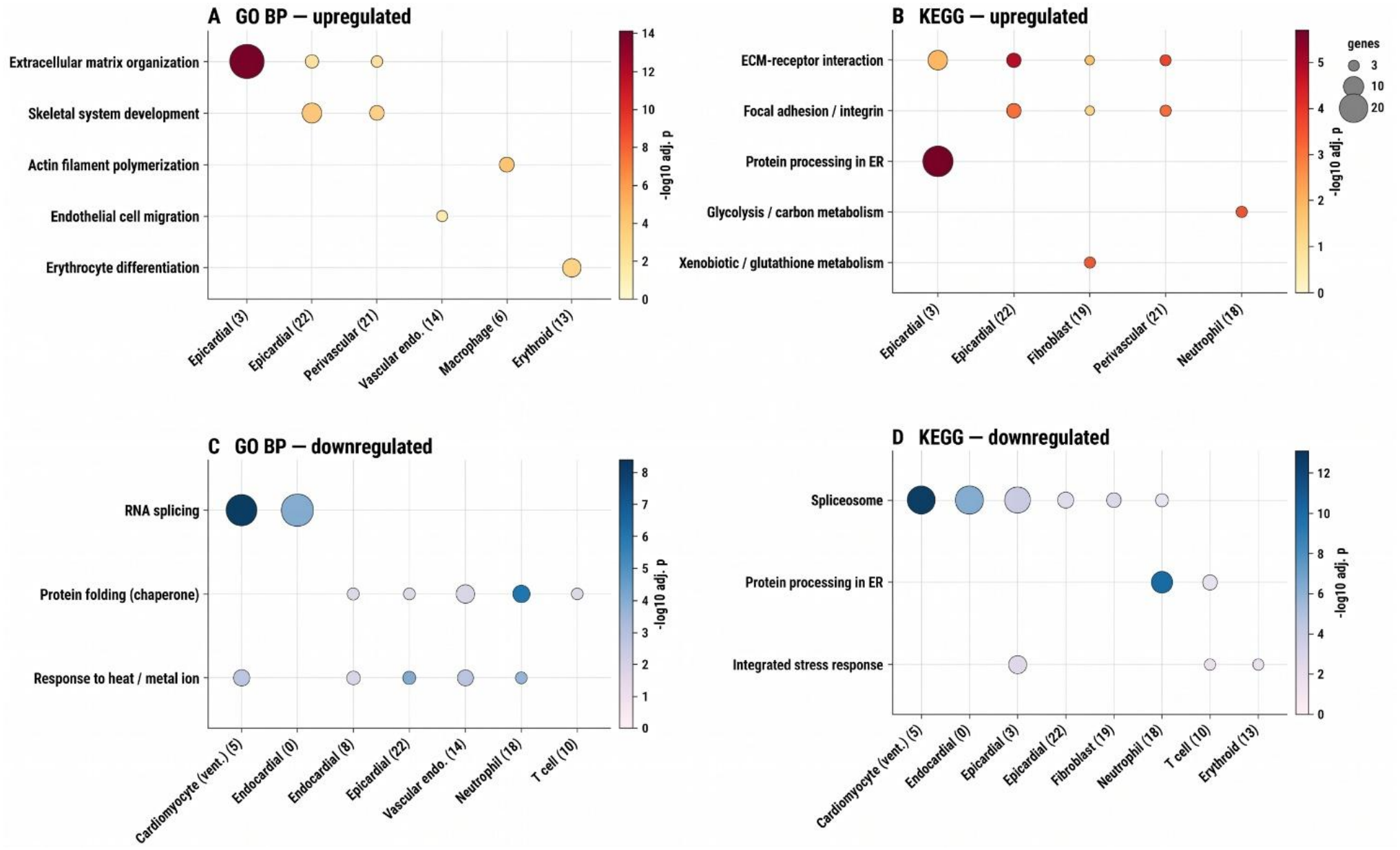
Cell-type-resolved functional enrichment of injury-responsive genes. Over-representation analysis of Injured-vs-Healthy differentially expressed genes. **(A)** GO BP and **(B)** KEGG terms enriched among up-regulated genes; **(C)** GO BP and **(D)** KEGG terms among down-regulated genes. GO and KEGG are shown as separate analyses, each with its own color scale, because their adjusted p-values are not directly comparable. Dot color = enrichment significance (−log₁₀ adjusted p; warm = up, cool = down), dot size = gene count; only terms at adjusted p < 0.05 (Benjamini–Hochberg) are shown. Rows are representative non-redundant terms (collapsed parent/child GO terms; full lists in **S5-S8 Tables**). Columns are interpretable annotated cell types (cluster ID in parentheses); low-confidence and ambient-contamination clusters are omitted. Cell types absent from a panel had no significant enrichment in that database and direction.

The immune and erythroid compartments displayed distinct programs. Macrophages upregulated actin-filament polymerization and capping (GO BP, adjusted p = 4.3 × 10⁻⁵), consistent with phagocytic and motile activation. Neutrophils upregulated glycolysis and carbon/amino-acid metabolism (KEGG, adjusted p = 3.0 × 10⁻⁴), aligning with the glycolytic shift observed in activated granulocytes. Erythroid cells were enriched for erythrocyte differentiation and homeostasis (GO BP, adjusted p = 3.6 × 10⁻⁴). Conversely, on the down-regulated side (**Fig 6C-D**), a suppression of RNA splicing/spliceosome and protein-folding (chaperone) machinery was shared across several populations and was most pronounced in the ventricular/sarcomeric cardiomyocyte cluster (cluster 5; GO RNA splicing adjusted p = 4.1 × 10⁻⁹; KEGG spliceosome adjusted p = 7 × 10⁻¹⁴). This observation is reported descriptively and is not interpreted as a directed regenerative program.

A crucial interpretive caveat is noted. While GO and KEGG terms associated with cardiac muscle contraction, myofibril assembly, and adrenergic signaling in cardiomyocytes appeared among the down-regulated gene sets, they were exclusively found in non-cardiomyocyte clusters. These terms were most strongly enriched in two low-confidence erythroid-thrombocyte progenitor clusters (clusters 17 and 20), more weakly in a third progenitor cluster (cluster 4), the lineage-nonspecific proliferating/cycling cluster (cluster 16), and the apln+ endothelial cluster (cluster 24), but never in the bona fide cardiomyocyte clusters (clusters 2 and 5). Given that genuine cardiomyocytes do not exhibit this signature, these terms most plausibly reflect ambient cardiomyocyte-transcript contamination in low-complexity or low-confidence clusters rather than a true loss of contractile identity. Consequently, these terms are excluded from biological interpretation, and the affected clusters are omitted from the main enrichment figure, being presented only in **S5-S8 Tables**.

### 3.6 Pseudotime trajectory analysis reveals cell-type-specific injury dynamics

To investigate whether cardiac cell populations traverse distinct transcriptional states during regeneration, Monocle3 pseudotime inference [30] was performed separately for five representative cardiac cell types. These cell types span major functional compartments: contractile (cardiomyocytes), endothelial (endocardial cells), epicardial/mesothelial (epicardial cells), stromal (fibroblasts), and immune (macrophages). Epicardial cells and fibroblasts, crucial for extracellular matrix production and scar formation during the injury response, were included despite the low abundance of fibroblasts. Each trajectory was rooted at the uninjured (0 dpi) state (**Fig 7A–E**). This selection focused on resident cardiac cell types central to the regenerative response rather than merely the most abundant populations. Abundant but blood-derived erythroid lineages, incidentally captured during whole-heart dissociation and treated as background (**Fig 3F**), were therefore excluded from trajectory analysis. Mapping per-cell pseudotime against the injury time course (**Fig 8A-8E**) demonstrated that the five cell types exhibited markedly different dynamics, rather than following a single shared injury trajectory.

**Fig 7.**
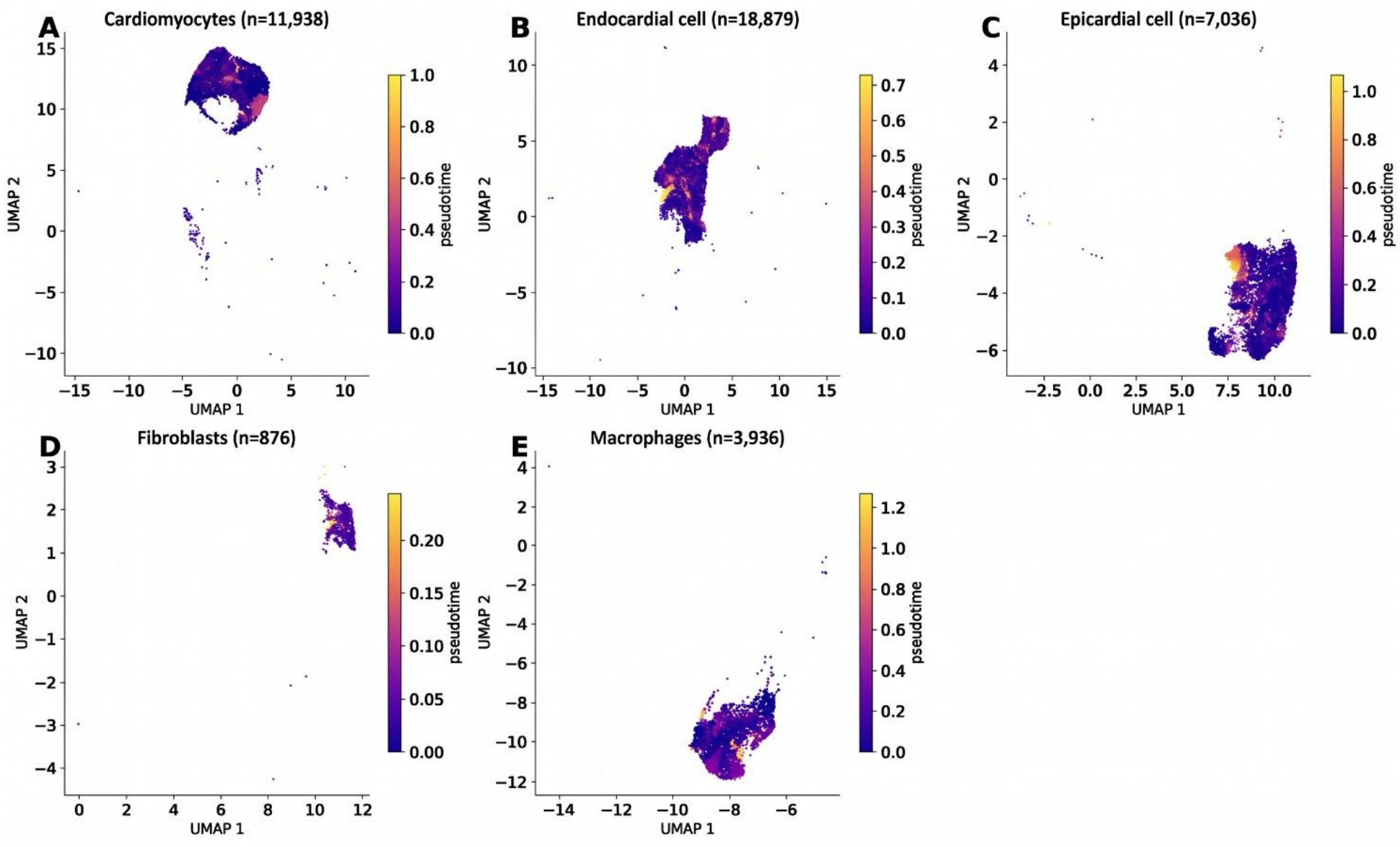
Pseudotime trajectory inference for five major cardiac cell types during zebrafish heart regeneration. Monocle3 pseudotime trajectories computed separately for **(A)** cardiomyocytes (clusters 2 and 5; n = 11,938 cells), **(B)** endocardial cells (clusters 0, 8 and 12; n = 18,879), **(C)** epicardial cells (clusters 3 and 22; n = 7,036), **(D)** fibroblasts (cluster 19; n = 876) and **(E)** macrophages (cluster 6; n = 3,936). Each subset was extracted from the integrated object and ordered with Monocle3 (learn_graph after cluster_cells), rooting the trajectory at the uninjured (0 dpi) state. Cells are plotted on the integrated UMAP embedding and coloured by per-cell pseudotime (dark = root/early, bright = advanced). The pseudotime colour scale differs per panel, reflecting the different trajectory lengths of each cell type.

**Fig 8.**
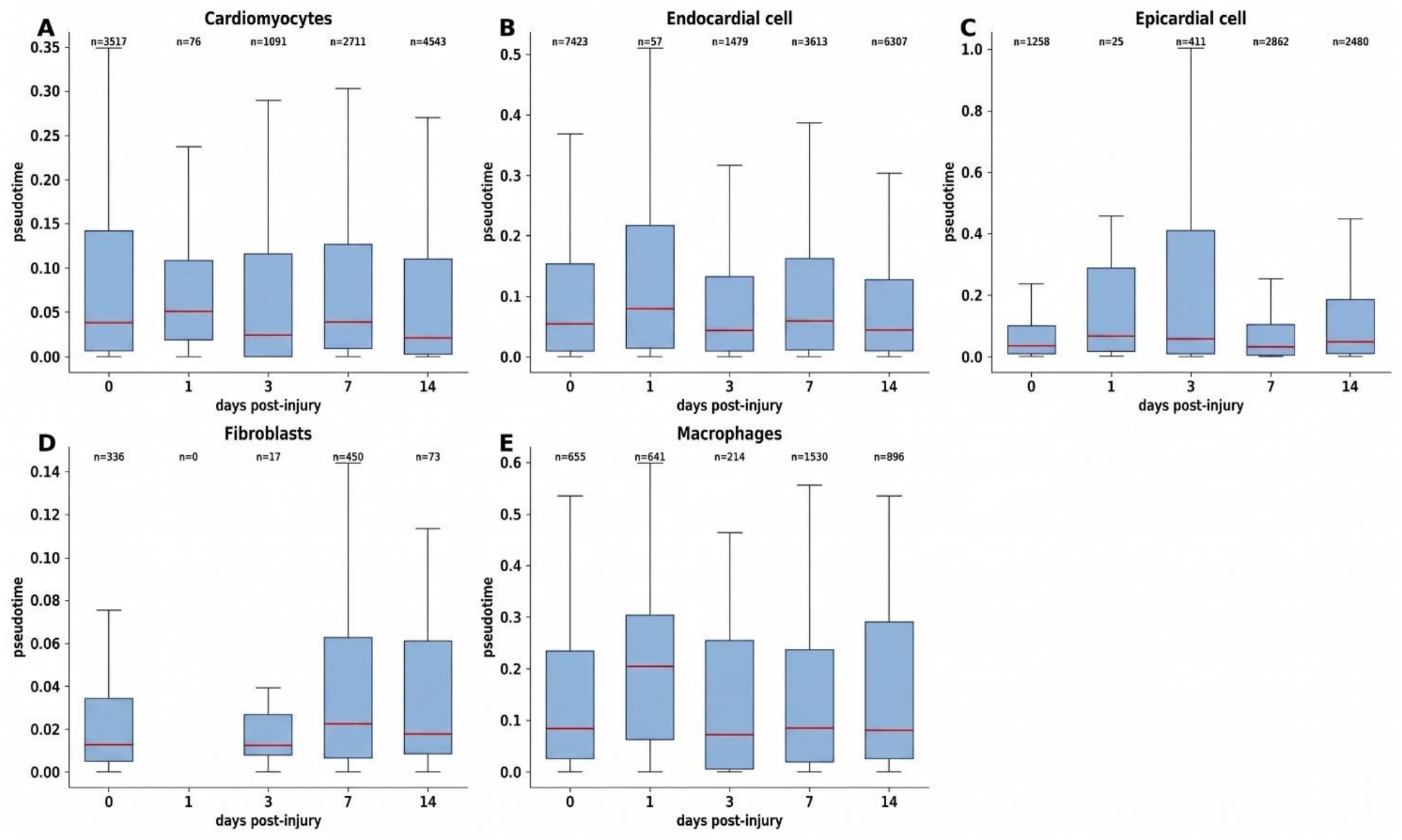
Pseudotime distribution across the injury time course is cell-type-specific. Per-cell pseudotime for each cell type, stratified by days post-injury (dpi): **(A)** cardiomyocytes, **(B)** endocardial cells, **(C)** epicardial cells, **(D)** fibroblasts, **(E)** macrophages. Boxes show the median and interquartile range; whiskers extend to 1.5× IQR (outliers omitted for clarity); n cells per time point is indicated below each box. Fibroblasts show progressive pseudotime advancement at 7–14 dpi, macrophages a sharp transient peak at 1 dpi, and epicardial cells a modest transient advancement at 1–3 dpi, whereas cardiomyocytes and endocardial cells show no consistent shift with injury. Statistical comparisons are reported in the Results.

Fibroblasts displayed the clearest injury-associated progression: the fraction of cells in the advanced pseudotime tail (above the 0 dpi 75th percentile) increased from 25% at baseline to 40.2% at 7 dpi and 34.2% at 14 dpi. Injured fibroblasts also exhibited a higher median pseudotime than healthy fibroblasts (0.022 vs. 0.013; Mann–Whitney p = 4.5 × 10⁻⁵). Macrophages, conversely, showed a sharp, transient advancement at 1 dpi (median pseudotime 0.205 vs. approximately 0.08 at all other time points; 45.2% of 1 dpi macrophages in the advanced tail compared to 25% at baseline; Kruskal–Wallis across time points p = 2.3 × 10⁻¹⁶), returning toward baseline by 3–7 dpi. Epicardial cells, the most transcriptionally responsive population by differential gene expression (DEG) count, demonstrated a more modest, transient early advancement: the advanced-tail fraction rose from 25% at baseline to 42.1% at 3 dpi (n = 411) before returning toward baseline by 7 dpi (25.8%), with a smaller secondary rise at 14 dpi (35.9%). The median difference between injured and healthy cells was small (0.038 vs. 0.034; Mann–Whitney p = 7.5 × 10⁻³), and the 1 dpi group was too small (n = 25) for reliable interpretation.

In contrast, cardiomyocytes and endocardial cells showed no consistent injury-associated progression. At the condition level, the pooled injured median pseudotime did not exceed the healthy (0 dpi) median for either population (cardiomyocytes: 0.028 vs. 0.039; endocardial cells: 0.050 vs. 0.054). Furthermore, the advanced-tail fraction remained close to baseline across the better-sampled injured time points (cardiomyocytes: 21.6–22.5% at 3–14 dpi; endocardial cells: 21.2–26.5% at 3–14 dpi, compared to 25% at baseline). The only time point with an elevated median in either population was 1 dpi (cardiomyocytes: 0.050; endocardial cells: 0.079); however, this group was severely undersampled after cell-type subsetting (n = 76 and 57, respectively). For cardiomyocytes, the 1 dpi median was not corroborated by the advanced-tail metric (18.4%, below the 25% baseline). For endocardial cells, the 1 dpi advanced-tail fraction was modestly elevated (35.1%), but given the very small cell numbers, we do not interpret the 1 dpi peak as a robust injury signal for either population. Although Kruskal–Wallis tests across time points were nominally significant for both populations, the effect sizes were negligible, likely attributable to the very large cell numbers rather than a biologically meaningful shift.

## Discussion

This meta-analysis integrates three independently generated zebrafish heart-injury scRNA-seq datasets into a single atlas comprising 77,375 cells across 26 clusters. The design aims to differentiate reproducible biological signals from dataset-specific technical variations, an assessment not possible with individual source studies. A principal outcome of this design was the identification of a convergent, cross-population pattern rather than an isolated response from a single cell type: three transcriptionally distinct stromal populations independently activated the same extracellular-matrix (ECM) program, and the major cardiac lineages resolved into distinct temporal trajectories post-injury. Given that these patterns are consistently observed across datasets varying in injury model, laboratory, and capture chemistry, they are unlikely to be artifacts of any single study, thus indicating a shared architecture of the zebrafish regenerative response [31]. This cross-dataset approach, at single-cell resolution, complements the recent organ-wide spatiotemporal atlas of the regenerating zebrafish heart [32] by identifying transcriptional programs that are reproducible across biologically independent cohorts.

The most consistent signal across datasets was a shared ECM organization and remodeling program within the stromal compartment. Epicardial cells, perivascular cells, and fibroblasts independently converged on ECM-associated enrichment. Specifically, epicardial cells demonstrated enrichment in extracellular-matrix organization (adjusted p = 6.9×10⁻¹⁵) and collagen fibril organization. Perivascular cells exhibited enrichment in ECM-receptor interaction, focal adhesion, and integrin signaling. Fibroblasts showed reproducible enrichment in ECM-receptor interaction (adjusted p = 0.017) with integrin and TGF-β signaling (adjusted p = 0.050 and 0.035) across all three datasets. The convergence of three developmentally distinct stromal populations on the same transcriptional program suggests that ECM remodeling is a coordinated, multi-source property of the regenerative niche rather than the activity of a single cell type. This interpretation is consistent with, and unifies, earlier single-lineage observations: injury-activated epicardial cells deposit fibronectin essential for regeneration [33]; Caveolin-1 marks an activated epicardial state crucial for the regenerative response [34]; and the matrix-bridging collagen Collagen XII is induced after cryoinjury from a heterogeneous cellular origin spanning both activated epicardium and fibroblasts [35]. Our data integrate these separate observations by demonstrating the co-occurrence of epicardial, perivascular, and fibroblast contributions as a single convergent program. In zebrafish, this ECM machinery is engaged transiently, contrasting with the pathological, non-resolving fibrosis observed after injury in the adult mammalian heart [36]. A potential molecular basis for this divergence is Prrx1b, which in zebrafish restricts fibrosis while promoting Nrg1-dependent cardiomyocyte proliferation [37], thereby linking ECM restraint to regeneration rather than scarring. Our recovery of a convergent but bounded stromal program across epicardium, perivascular cells, and fibroblasts provides cross-dataset, single-cell-resolved support for the model in which activated fibroblasts arising from epicardial and endocardial sources adopt pro-regenerative rather than fibrotic states [19].

The immune compartment exhibited distinct, lineage-appropriate transcriptional programs that were consistently observed across datasets. Macrophages demonstrated an upregulation of actin-filament polymerization and capping (adjusted p = 4.3 × 10⁻⁵), indicative of phagocytic and motile activation. This was accompanied by a sharp, transient advancement in pseudotime at 1-day post-injury (dpi), followed by a return toward baseline. Neutrophils upregulated glycolysis (adjusted p = 3.0 × 10⁻⁴) and carbon/amino-acid metabolism, consistent with the metabolic shift associated with activated granulocytes. The rapid, self-resolving mobilization of neutrophils is a well-documented early event that facilitates the epicardial regenerative response after zebrafish heart injury [38]. Our observed transient macrophage signature aligns with the requirement for an early inflammatory wave, during which macrophages transition from inflammatory to reparative phenotypes, thereby facilitating cardiomyocyte proliferation and angiogenesis [16]. In the larval zebrafish heart, this coupling is direct, with macrophages promoting cardiomyocyte proliferation by inducing epicardial *vegfaa* expression [39]. The proportional increase in macrophages (3.2% to 5.7%), T cells (2.8% to 4.1%), and neutrophils (0.2% to 1.5%) in injured hearts relative to healthy hearts supports this inflammatory recruitment, although these compositional shifts are reported descriptively and were not subjected to formal differential-abundance testing.

Pseudotime analysis elucidated the temporal structure of the cellular response in a cell-type-specific manner. The ability to compare across lineages, facilitated by analyzing all five cell types on a common embedding, was a direct outcome of the integrated study design. Fibroblasts exhibited a progressive transcriptional advancement, concentrated at 7–14 dpi (injured median 0.022 vs. healthy 0.013; p = 4.5 × 10⁻⁵), consistent with their role in the later, reparative phase. Macrophages displayed the transient 1 dpi shift previously noted, while epicardial cells showed a more modest, transient advancement at 1–3 dpi, consistent with early epicardial activation. In contrast, cardiomyocyte and endocardial populations did not exhibit a consistent injury-associated trajectory. We interpret this finding conservatively: the absence of a continuous cardiomyocyte trajectory does not imply transcriptional inertness after injury (as differential expression identified condition-dependent changes within these clusters), but rather that, when all cardiomyocytes are pooled, their response did not resolve into an ordered pseudotemporal continuum at this resolution. This is the expected signature if the regenerative cardiomyocyte response is concentrated in a minority border-zone population. Prior studies establishing that zebrafish regenerate myocardium through dedifferentiation and proliferation of pre-existing cardiomyocytes identified this as a spatially restricted, border-zone process [40, 41]. Furthermore, single-nucleus profiling resolves injured-heart cardiomyocytes into functionally distinct stress-response, myofibril-assembly, proliferative, and contractile states rather than a single ordered path [42], and a discrete sox10+ cardiomyocyte subset carries disproportionate proliferative capacity [43]. Therefore, pooling across the entire lineage dilutes a signal that is present but numerically minor. This reflects a limitation of trajectory inference on bulk cell-type clusters rather than evidence of cardiomyocyte quiescence. Accordingly, we consider cardiomyocyte cell-cycle reentry as established context [44] rather than a finding of this study.

Beyond the injury-response programs, integrated clustering resolved populations that are challenging to delineate within a single dataset. The endocardium was segmented into three co-existing transcriptional states: a Notch-active state (notch1b+/efnb2b+), a flow-responsive state (klf2b+/nppc+, consistent with KLF2’s role as a shear-stress-responsive endothelial transcription factor), and a smaller hemostatic/immune-associated state (vwf+/cfd+). This indicates greater endocardial heterogeneity in the adult zebrafish heart than a single endocardial annotation would capture. We also identified a discrete lymphatic endothelial population (lyve1a/lyve1b+). Cardiac lymphatic vessels undergo extensive lymphangiogenesis after cryoinjury and support adult zebrafish heart regeneration [45], providing an independent biological rationale for this cluster. At the signaling level, zebrafish heart regeneration is orchestrated by an interconnected network of developmental pathways, including Wnt/β-catenin [46, 47], Notch [48, 49], Hippo-YAP [50], FGF [51], and TGF-β [52]. Cardiomyocyte proliferation is coupled to metabolic reprogramming via Nrg1/ErbB2 [9] and to cardiogenic transcription-factor programs [53]. We emphasize that our study did not directly test these pathways. Instead, our mechanistic claims are restricted to the programs identified in our enrichment analysis: extracellular-matrix organization and remodeling, ECM-receptor interaction, macrophage actin-cytoskeleton dynamics, neutrophil glycolysis, and a shared downregulation of RNA-splicing machinery and MAPK signaling. These pathways are cited as established contextual information. One of these pathways is relevant to interpreting the absence of a cardiomyocyte trajectory: Yap is required for scar formation but not for cardiomyocyte proliferation in zebrafish [50], which aligns with our observation of a pronounced stromal/ECM (scar-related) trajectory alongside the absence of an ordered cardiomyocyte trajectory.

Several limitations should be acknowledged. Despite rigorous quality control and reciprocal-PCA integration, residual batch effects across three independently generated datasets may influence clustering and differential expression. We mitigated this through sample-level (pseudobulk) differential testing and by flagging clusters dominated by a single dataset. One dataset (GSE159032) originates from a transgenic reporter line, and the injury models are not entirely uniform across datasets, potentially contributing to biological heterogeneity. Several low-abundance or low-complexity clusters exhibited ambient-transcript enrichment artifacts (e.g., cardiac-contraction terms appearing in non-cardiomyocyte progenitor clusters), which we identified and excluded from biological interpretation rather than reporting as genuine signals. The compositional shifts between healthy and injured hearts are descriptive and were not subjected to formal differential-abundance testing. Finally, de novo doublet detection and ambient-RNA correction were not performed, as the analysis utilized the authors’ deposited count matrices. Pseudobulk aggregation and stringent canonical-marker annotation limit, but do not eliminate, the influence of residual doublets. The analysis is confined to adult zebrafish and to time points up to 14 days post-injury (dpi).

By dissecting the zebrafish cardiac injury response into cell-type-specific programs and placing them within a common temporal and transcriptional framework, this meta-analysis provides a cell-resolved resource. It characterizes the injury response as a partitioned, multi-compartment process rather than a single tissue-wide program. The most notable feature is the convergence of three stromal populations on a shared, transient ECM program that is pro-regenerative in zebrafish but engages molecular machinery also associated with maladaptive fibrosis in mammals. Because scar formation and cardiomyocyte proliferation are genetically separable in this system [37, 50], the stromal ECM program and its cellular sources represent a rational focus for understanding why the same remodeling machinery resolves in zebrafish but persists in mammals. Incorporating additional datasets, later time points, matched injury models, and spatial transcriptomics [32] will refine the cellular choreography described here and test whether the convergent programs identified in this integrated atlas represent generalizable control points of successful heart regeneration.

## Conclusions

This meta-analysis integrates three independent zebrafish heart-injury scRNA-seq datasets into a comprehensive atlas of 77,375 cells across 26 clusters, offering a cross-dataset, cell-type-resolved perspective on the regenerative response. Pseudobulk differential expression identified 3,329 significant injury-responsive gene–cluster associations, distributed unevenly across cell types. The most pronounced transcriptional changes were observed in the stromal compartment, rather than in cardiomyocytes, with epicardial, perivascular, and fibroblast populations converging on extracellular-matrix organization and remodeling programs. This establishes stromal ECM reorganization as the most reproducible cross-dataset signature of injury. Concurrently, a relative expansion of immune populations was noted. At the trajectory level, the clearest pseudotime progression was evident in fibroblasts, alongside a transient early advancement in macrophages and epicardial cells. In contrast, cardiomyocytes and endocardial cells exhibited no consistent shift at this resolution. Collectively, these data indicate that the zebrafish cardiac injury response is partitioned across distinct cell types rather than being uniform, with a reproducible stromal ECM-remodeling program as its dominant characteristic. By distinguishing reproducible signals from dataset-specific variations, this work provides a reusable reference atlas and a set of testable, cell-type-specific hypotheses centered on stromal ECM remodeling for future functional and cross-species investigations of cardiac repair.

## Supporting information

**S1 Table.** PRISMA dataset identification and screening record for all candidate GEO series, with per-record screening decisions.

**S2 Table.** Summary of publicly available zebrafish scRNA-seq datasets used in this meta-analysis

**S3 Table.** Marker genes in 26 different cell type clusters

**S4 Table.** Differentially expressed genes

**S5 Table.** Gene Ontology (GO) enrichment analysis (Upregulation)

**S6 Table.** Gene Ontology (GO) enrichment analysis (Downregulation)

**S7 Table.** KEGG Pathway analysis (Upregulation)

**S8 Table.** KEGG Pathway analysis (Downregulation)

## Availability of data and materials

All data analyzed in this study are publicly available. The three single-cell RNA-sequencing datasets were retrieved from the NCBI Gene Expression Omnibus (GEO) under accessions GSE227190 (BioProject PRJNA943553), GSE159032 (BioProject PRJNA667451), and GSE262689 (BioProject PRJNA1093008). All other data supporting the article are included within the article and its supplementary information files.

## Authors’ contributions

**Sayed Mashequl Bari**: Conceptualization, methodology, data curation, software, formal analysis, visualization and Writing-original draft. **Fouzia Mostafa:** Data curation, formal analysis, Writing-original draft. **Zabid Rahman:** Methodology and data curation; **Muhaiminur Hossain:** Writing-review & editing; **Md. Arifur Rahman:** Writing-review & editing; **Mahmuda Begum:** Writing-review & editing, and **Md. Mostafa Uddin Helal**: Writing-review & editing. All authors reviewed and approved the final version and are accountable for its content.

## Ethics Statement

This study involved no experimental work on live animals, human participants, or biological tissue samples. All analyses were performed using publicly available data and computational methods. No institutional ethics approval was required.

**Consent for publication**: All authors have read and approved the final manuscript and provided their consent for publication.

